# Repurposing DNA Relaxases for Direct DNA Ligation in Mammalian Cells

**DOI:** 10.64898/2026.12.08.772387

**Authors:** Noah R. Rakestraw, Kate T. Beerensson, Divya Adabala, Shruti Sreekanth, Jordan G. Lewis, Coleen M.D. Peggs, Dipan Das, Piyush K. Jain

**Affiliations:** Department of Molecular Genetics and Microbiology, College of Medicine, University of Florida, Gainesville, FL, USA; Department of Biomedical Engineering, University of Florida, Gainesville, FL, USA; Department of Chemical Engineering, University of Florida, Gainesville, FL, USA; College of Public Health and Health Professions, University of Florida, Gainesville, FL, USA; UF Health Cancer Institute, University of Florida, Gainesville, FL, USA

## Abstract

Conjugative relaxases mediate DNA cleavage and joining during horizontal gene transfer through covalent phosphotyrosine protein–DNA intermediates, offering opportunities for their repurposing as molecular biotechnology tools. Although these enzymes have been studied in the context of bacterial conjugation, their potential as standalone catalysts for intermolecular DNA ligation in mammalian cells remains largely unexplored. Here, we comparatively characterize three plasmid-encoded conjugative relaxases, TraI, TrwC and MobA. Biochemical assays and high-throughput sequence preference profiling reveal distinct donor and acceptor sequence preferences, with MobA exhibiting broader acceptor sequence tolerance than TrwC and TraI. We assess their activity following delivery of preassembled covalent relaxase–DNA complexes to human cells and demonstrate ligation efficiencies up to 50% and 39% for TrwC and MobA, respectively. MobA additionally supports intermolecular ligation to synthetic dsDNA acceptors in cells. Together, these findings demonstrate the potential of DNA relaxases as standalone DNA-joining tools and establish a biochemical foundation for their application in mammalian nucleic acid engineering.

## INTRODUCTION

Repurposing naturally occurring enzymes has enabled the development of powerful tools for the manipulation of nucleic acids. For example, CRISPR–Cas systems, which protect bacteria and archaea against invading genetic material, have been repurposed for RNA-guided binding or cleavage of DNA or RNA targets^1–5^. Prominent genome editing tools include base editors, which install single-nucleotide substitutions, and conventional prime editors, which can introduce short insertions, deletions, or substitutions^6–8^. More recent tools have expanded on prime editing and/or incorporated recombinases to enable insertion of large DNA cargo^9–12^. These advances motivate the investigation of complementary DNA-joining chemistries.

To this end, we sought to characterize enzymes with the potential to ligate DNA cargo directly to a compatible DNA terminus. We hypothesized that enzymes capable of covalently binding a donor DNA molecule and subsequently transferring it to an acceptor terminus could provide a foundation for a more direct approach to DNA joining in mammalian cells. DNA relaxases are promising candidates for this application because they cleave DNA to form a covalent phosphotyrosine linkage and can subsequently ligate the bound DNA strand to an acceptor bearing a 3′ hydroxyl^13–16^.

Relaxases are unique to bacteria and facilitate the horizontal gene transfer of DNA^13–17^. Most characterized relaxases are involved in the conjugative transfer of bacterial plasmids, although others mediate the transfer of integrative mobile elements^17–21^. During plasmid conjugation, the relaxase binds the origin of transfer (oriT) on its cognate plasmid and nicks one strand at a specific position (*nic*), forming a covalent 5′ phosphotyrosine linkage with the strand to be transferred. The relaxase and additional accessory proteins assemble at the oriT to form the relaxosome, and the resulting relaxase–ssDNA complex is transferred to a recipient cell through a type IV secretion system (T4SS) encoded by the plasmid itself or by a compatible helper element^22,23^. In the recipient cell, the relaxase catalyzes intramolecular ligation to circularize the transferred strand. DNA synthesis in the donor and recipient cells restores dsDNA plasmids, effectively completing the conjugation process^17^. Purified DNA relaxases can also cleave ssDNA oligonucleotides containing a partial oriT sequence spanning the nic site, recapitulating covalent complex formation with a donor DNA molecule. This covalent complex can then undergo intermolecular strand transfer, joining the bound donor strand to the free 3′ hydroxyl terminus of a separate ssDNA acceptor bearing the cognate oriT-derived sequence^15,24–26^.

Although these reactions have been studied extensively in the context of conjugation, repurposing relaxases as standalone DNA-joining tools requires comparative characterization of their substrate requirements and evaluation of their ligation activity following delivery to mammalian cells. Here, we investigate direct DNA ligation following delivery of covalent relaxase–DNA complexes assembled in vitro, in which the enzyme carries its own donor DNA. We first characterize complex formation and intermolecular ligation by three plasmid-encoded relaxases, TraI, TrwC, and MobA, and use high-throughput sequence profiling to define their donor and acceptor sequence preferences. We then demonstrate that delivery of preassembled TrwC–DNA and MobA–DNA complexes enables direct ligation to separately supplied DNA acceptors in mammalian cells. Together, these findings establish a biochemical foundation for relaxase selection and demonstrate a strategy for deploying their DNA-joining activity in mammalian cells.

## RESULTS

### DNA Relaxases Form Covalent Complexes and Catalyze Intermolecular Ligation

Plasmid-encoded DNA relaxases catalyze the cleavage and joining reactions required for DNA transfer. A relaxase recognizes its cognate oriT and cleaves one DNA strand at the *nic* site. This reaction forms a covalent 5′ phosphotyrosine linkage between the relaxase and the strand destined for transfer. The relaxase–DNA covalent complex then assembles with several other proteins to form a functional relaxosome complex, which subsequently transfers the covalent complex to an adjacent bacterial cell via T4SS^17,20,27^ (Fig. 1a). Initial cleavage generates a free 3′ hydroxyl and covalently attaches the relaxase to the 5′ end of the nicked strand through a phosphotyrosine linkage. In the recipient cell, the 3′ hydroxyl at the end of the transferred strand becomes the acceptor site for intramolecular ligation (Fig. 1a,b).

**Figure 1:**
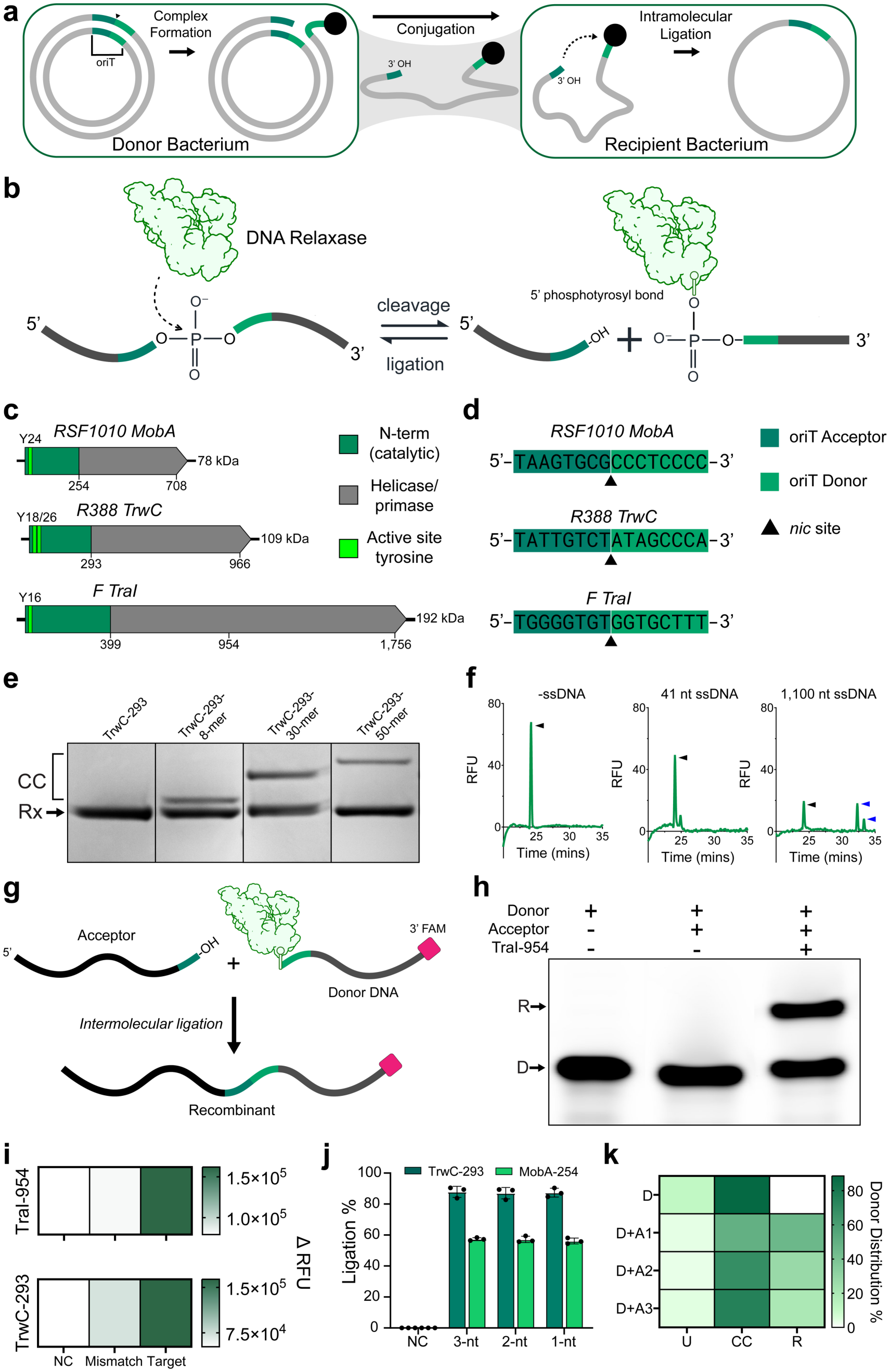
DNA Relaxases Form Covalent Complexes and Catalyze Intermolecular Ligation. **a)** Plasmid conjugation via relaxases during horizontal gene transfer. **b)** Mechanism of relaxase cleavage and re-ligation equilibrium, showing relaxase**–**DNA 5′ phosphotyrosine linkage. **c)** Protein size and domain organization for F TraI, R388 TrwC, and RSF1010 MobA relaxases. **d)** Relaxase oriT sequences surrounding the *nic* site for F TraI, R388 TrwC, and RSF1010 MobA relaxases. **e)** 4-12% Bis-Tris SDS-PAGE analysis of TrwC-293 incubated without donor DNA or with donor DNA yielding covalent complexes carrying 8-, 30-, or 50-nt DNA fragments. Rx = free TrwC-293 protein. CC = TrwC-293–ssDNA covalent complex. **f)** Capillary electrophoresis of MobA-254 relaxase incubated without donor DNA or with donor DNA yielding covalent complexes carrying 41- or 1,100-nt DNA fragments. Black arrows indicate free MobA-254 protein and blue arrows indicate MobA-254–ssDNA covalent complex. RFU = relative fluorescence units. **g)** Mechanism of relaxase intermolecular ligation of a donor ssDNA to an acceptor ssDNA with a 3′ hydroxyl. **h)** 15% TBE**–**urea PAGE analysis of F TraI-954 intermolecular ligation reactions. D = free FAM-labeled donor DNA. R = recombinant intermolecular ligation product. **i)** FRET-based intermolecular ligation assay for TraI-954 and TrwC-293. ΔRFU = change in relative fluorescence units. NC = negative control (no donor). Mismatch = ssDNA acceptor for opposite relaxase. Target = cognate ssDNA acceptor. Values are the mean of n=3 technical replicates. **j)** Quantification of the intermolecular ligation efficiency of 1-3 nt donor fragments via 15% TBE**–**urea PAGE analysis for TrwC-293 and MobA-254 relaxases. Ligation efficiency was calculated as ligated donor divided by total donor, multiplied by 100. Data are presented as mean ± 1 SD from three technical replicates (n = 3). **k)** Distribution of donor DNA among uncut, covalent-complex, and recombinant states during TrwC-293 intermolecular ligation reactions. D = donor and A1-A3 are three different acceptors. U = uncut donor, CC = donor in covalent complex, and R = donor in recombinant form.

Previous studies demonstrated relaxase cleavage and strand-transfer activity using ssDNA donor oligonucleotides containing an oriT fragment that spans the *nic* site^15,24,25^ (Fig. 1b,d). We purified and tested both full-length relaxases and C-terminal truncations, focusing on the three truncated proteins: TraI-954 from F, TrwC-293 from R388, and MobA-254 from RSF1010^14,16,27–30^ (Fig. 1c and Fig. S1a,b). The N-terminal transesterification domain can catalyze cleavage and ligation of ssDNA substrates independently of the C-terminal domain^25,31,32^ (Fig. 1c). To assess covalent complex formation, we incubated each protein with an ssDNA donor containing its cognate oriT fragment. We then analyzed the reactions by SDS-PAGE because denaturing conditions enable detection of mobility shifts due to covalent complex formation. All three relaxases formed covalent complexes, with the magnitude of the mobility shift correlating with the size of the donor DNA (Fig. 1b,e and S1c). We next tested whether MobA-254 could cleave and covalently attach to a longer ssDNA substrate. MobA-254 efficiently formed a covalent complex to a 1,100-nt donor fragment, but capillary electrophoresis resolved two distinct covalent complexes (Fig. 1f). The second complex is consistent with cleavage and covalent attachment at an additional, noncanonical site.

We next evaluated the ability of the three DNA relaxases to be repurposed to catalyze intermolecular ligation. After allowing each relaxase to form a covalent complex with its ssDNA donor, we added a cognate ssDNA acceptor bearing a free 3′ hydroxyl (Fig. 1g). Using denaturing TBE–urea PAGE, we observed that all three relaxases efficiently joined the donor and acceptor strands to form a recombinant ssDNA product (Fig. 1h and S2a,b). We also developed a FRET-based reporter assay in which the change in fluorescence served as a readout for strand transfer activity. Ligation activity was highest with the cognate wild-type ssDNA acceptor, although we also detected low levels of activity when a mismatched acceptor was paired with TrwC-293 (Fig. 1i). Finally, we tested how short a DNA fragment the relaxases could transfer. We designed ssDNA donors that, upon cleavage, would leave three, two, or one nucleotide covalently attached to the relaxase. Both MobA-254 and TrwC-293 could transfer a single nucleotide to the acceptor with comparable efficiencies to two- and three-nucleotide fragments (Fig. 1j). Lastly, to examine the distribution of donor DNA during an intermolecular ligation reaction, we incubated TrwC-293 relaxase with a donor and then added three different acceptors in separate reactions. After the acceptors were added, we observed a redistribution of donor DNA from the uncut and covalent-complex states toward the ligated product (Fig. 1k). Together, these results establish relaxases as versatile DNA-joining enzymes, capable of forming covalent complexes with kilobase-length ssDNA and catalyzing intermolecular transfer of donor fragments as small as a single nucleotide.

### Relaxases Exhibit Distinct Donor and Acceptor Sequence Preferences

During conjugation, relaxases recognize their cognate oriT and cleave one strand at the *nic* site. Repurposing these enzymes for intermolecular ligation requires an understanding of their sequence preferences for both donor and acceptor DNA. We first examined how well F TraI-954 tolerated single-nucleotide transversions in the acceptor strand. Beginning at position −2 relative to the ligation junction, we tested nine acceptor variants and compared their ligation efficiencies with that of the wild-type acceptor. Transversions closer to the intermolecular ligation junction attenuated activity to a greater degree, while mutations at position -9 or -10 had minimal effects on efficiency (Fig. 2a and Fig. S3a). We next performed the same experiments using MobA-254 and single-nucleotide transversions in its cognate acceptor strand. MobA-254 showed a greater sequence tolerance compared to TraI-954, with many of the mutated acceptors performing better than the wild-type sequence (Fig. 2b and Fig. S3b). We then tested a series of acceptors with larger substitutions that retained between four and sixteen wild-type nucleotides adjacent to the ligation junction. TraI-954 maintained high intermolecular ligation efficiency until the mutated region was less than ten nucleotides away from the ligation junction (Fig. 2c and Fig. S3c).

**Figure 2:**
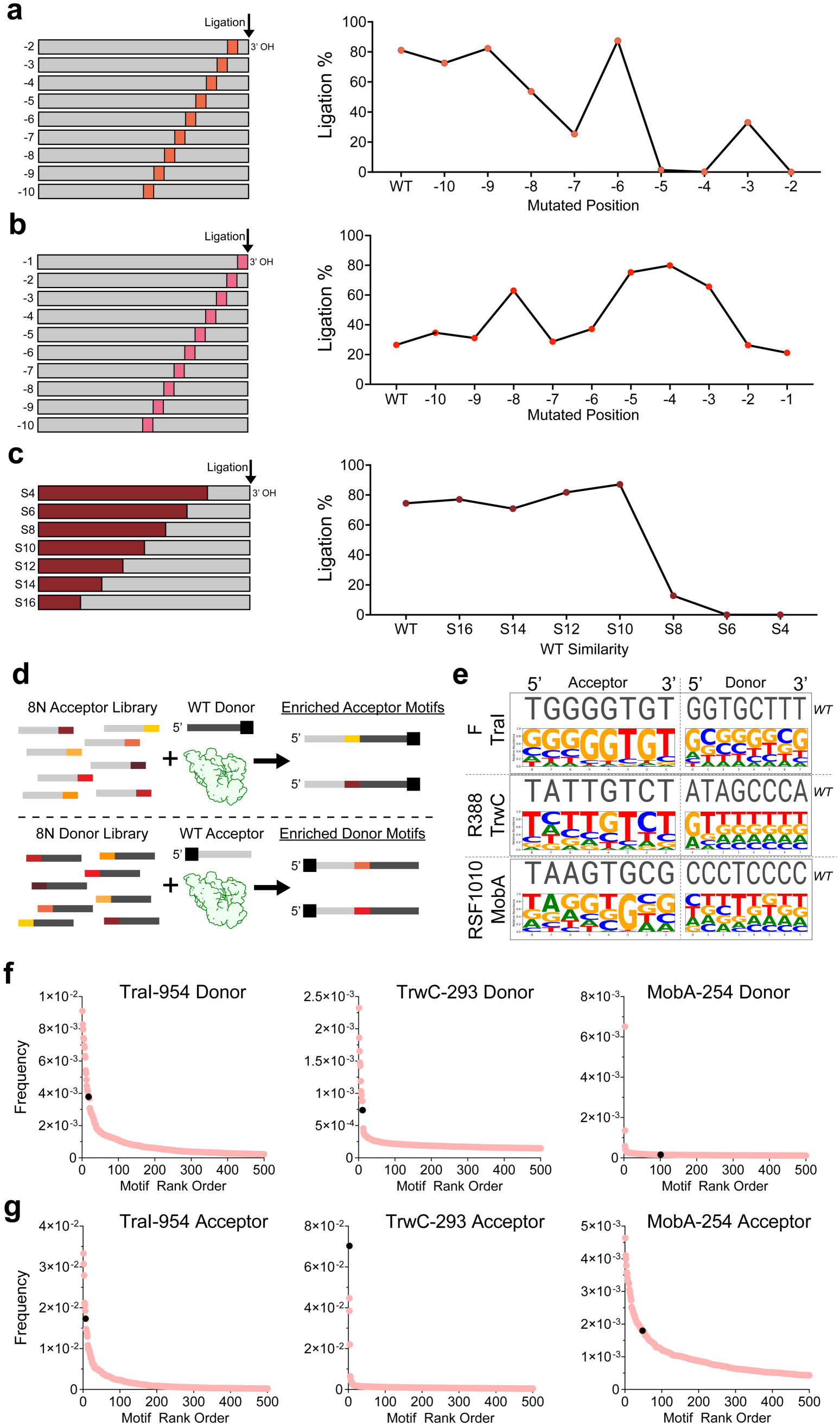
Relaxases Exhibit Distinct Donor and Acceptor Sequence Preferences. Intermolecular ligation via **a**) TraI-954 or **b**) MobA-254 with mutant acceptor ssDNA containing single-nucleotide substitutions. **c)** Intermolecular ligation via TraI-954 with mutant acceptor ssDNA containing multi-nucleotide substitutions. Oligos described as SX, where X is the number of wild-type nucleotides adjacent to the ligation junction. Colored regions indicate mutant nucleotides. Black arrow indicates 3′ hydroxyl ligation junction. Quantification via 15% TBE–urea PAGE. Ligation efficiency was calculated as ligated donor divided by total donor, multiplied by 100. **d)** High-throughput identification of sequence specificities using donor or acceptor libraries containing eight randomized nucleotides (colored regions) with a biotinylated (black square) acceptor or donor, respectively. **e)** Sequence logo motifs generated from biotin library intermolecular ligation reactions. Donor-library and acceptor-library reactions were performed separately. **f)** Donor and **g)** acceptor rank order plots of the 500 most abundant sequences enriched in the library intermolecular ligation reactions. Black dots represent the wild-type donor and acceptor sequence for each respective relaxase. Rankings reflect recovered motif abundance.

Building on our analysis of TraI-954 acceptor preferences, we next examined donor and acceptor sequence preferences across TraI-954, MobA-254, and TrwC-293. We developed a high-throughput assay to identify the sequences tolerated by each relaxase and compare their relative abundance among ligation products. For each relaxase, we designed separate donor and acceptor libraries containing randomized nucleotides flanking the intended ligation junction. We selected an eight-nucleotide library length because our earlier experiments showed a lower tolerance for mutations within this distance (Fig. 2a-c). We tested each donor library with a biotinylated wild-type acceptor and each acceptor library with a biotinylated wild-type donor (Fig. 2d). Biotin pulldown then recovered ligation products, enriching the most efficient donor and acceptor sequences.

We generated sequence logos for the donor and acceptor libraries of all three relaxases (Fig. 2e). The logos revealed strong nucleotide preferences at specific positions relative to the ligation junction. For example, TraI-954 showed a strong preference for the wild-type TGT motif at positions −3 to −1 in the acceptor. TrwC-293 tolerated both the wild-type adenine and guanine at position +1 within the donor, indicating a preference for a purine at this position. To examine preferences for complete 8-nt motifs, we ranked the recovered sequences by abundance. Among the 500 most abundant sequences, several donor and acceptor motifs occurred more frequently than their wild-type counterparts (Fig. 2f,g and Fig. S3d-f). Wild-type motifs also consistently ranked among the most abundant sequences, and the wild-type TrwC-293 acceptor ranked first in its library, supporting the validity of the assay. For TrwC-293, sequence frequency dropped steeply after the wild-type acceptor, indicating a strong preference for this sequence. In contrast, the frequency declined more gradually across the ranked acceptors for MobA, indicating broader tolerance of acceptor variation during intermolecular ligation. This finding extends previous observations of more promiscuous ligation activity by MobA^24^.

### Relaxase–DNA Complexes Perform Ligation in Mammalian Cells

Given the efficient intermolecular ligation we observed on the bench, we asked whether DNA relaxases could also catalyze this reaction in mammalian cells. We first delivered ssDNA acceptors to HEK293T cells and, six hours later, delivered preassembled covalent relaxase–ssDNA donor complexes (Fig. 3a). The culture medium was replaced before the second delivery, reducing the opportunity for extracellular ligation. TrwC-293 relaxase complexes were initially purified prior to delivery to cells to remove free relaxase and free donor DNA, however this was not a required step (Fig. 3b). We detected the ligation product by junction-specific qPCR and visualized the labeled product directly by denaturing TBE–urea PAGE of cell lysates (Fig. 3c,d). Both TrwC-293 and MobA-254 efficiently ligated ssDNA donors to their cognate ssDNA acceptors in HEK293T cells, achieving precise ligation efficiencies of 50% and 39%, respectively, with the best performing sequence configurations (Fig. 3c-g). Sanger sequencing of TrwC-293 ligation products verified the fidelity of the strand transfer at the ligation junction (Fig. 3g). TraI-954, although highly active on the bench, showed no detectable intermolecular ligation activity in HEK293T cells under the conditions tested (Fig. 3e,f).

**Figure 3:**
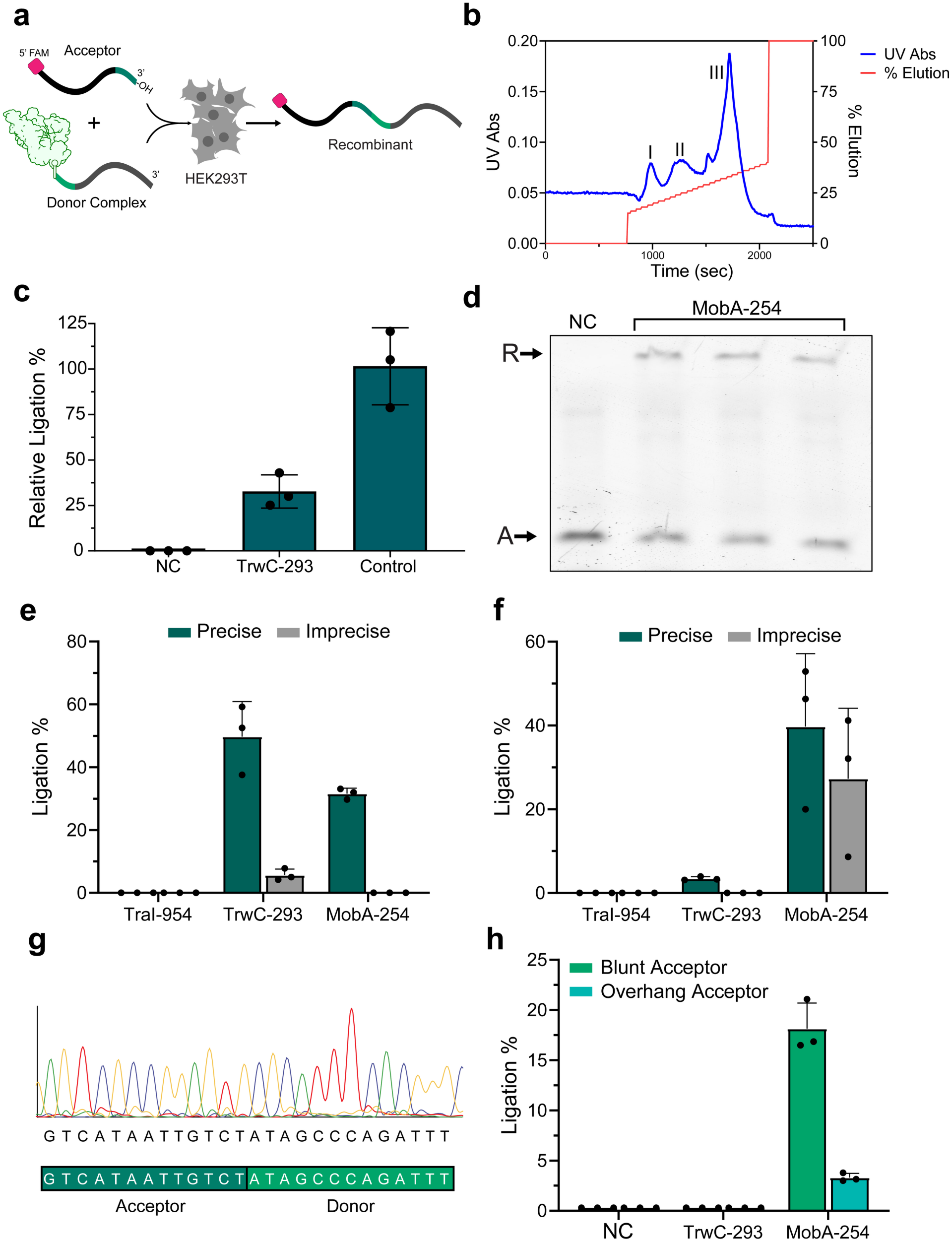
Relaxase–DNA Complexes Perform Ligation in Mammalian Cells. **a)** Delivery of acceptor DNA and relaxase covalent complex into HEK293T cells. Relaxase covalent complexes were formed outside the cells and delivered six hours after the acceptor. **b)** FPLC anion-exchange chromatography of TrwC-293 relaxase–ssDNA donor covalent complex. Peak I = free TrwC-293 relaxase, peak II = TrwC-293-donor covalent complex, and peak III = free donor ssDNA. % Elution = Percentage of elution buffer. **c)** qPCR-based quantification of ligation efficiency for TrwC-293 in HEK293T cells. NC = proteinase K-treated covalent complex. Control = synthetic recombinant ssDNA. Junction-specific qPCR signals were normalized to a co-transfected control oligonucleotide using ΔΔCt normalization. Samples receiving full-length synthetic recombinant ssDNA served as the calibrator, with their mean normalized signal set to 100%. **d)** Representative image of 15% TBE–urea PAGE analysis of lysate from cells treated with MobA-254–donor complexes and acceptor DNA. A = free FAM-labeled acceptor DNA. R = recombinant intermolecular ligation product. NC = proteinase K-treated covalent complex. MobA-254 = active covalent complex delivery. **e,f)** In-cell intermolecular ligation efficiencies of cognate ssDNA donors and ssDNA acceptors for TraI-954, TrwC-293, and MobA-254. **e)** and **f)** used different donor sequences; donors in **e)** additionally carried a 3′ biotin modification. Products were classified as putatively precise or imprecise based on migration relative to the expected product size. **g)** Representative Sanger sequencing trace of a TrwC-293 ligation product recovered from cells in panel **e)**. **h)** In-cell intermolecular ligation efficiencies of cognate ssDNA donors and blunt or 5′ overhang dsDNA acceptors for TrwC-293 and MobA-254. For panels **e**, **f**, and **h**, ligation efficiency was calculated as ligated acceptor divided by total acceptor, multiplied by 100. Data represent the mean ± 1 SD of three independently transfected wells (n = 3).

We next tested whether the relaxases could ligate an ssDNA donor to dsDNA acceptors bearing either a blunt end or a 5′ overhang. These substrates mimic the ends of double-strand breaks generated by Cas9 and Cas12a, respectively. We detected no TrwC-293-mediated ligation to either dsDNA acceptor, whereas MobA-254 supported ligation to blunt ends and ends bearing a 5′ overhang, with mean ligation efficiencies of 18% and 3%, respectively (Fig. 3h).

## DISCUSSION

DNA relaxases catalyze DNA cleavage to generate a covalent phosphotyrosine intermediate that can subsequently undergo ligation to a different DNA molecule. This chemistry provides an opportunity to repurpose these enzymes for direct intermolecular DNA joining. Here, we characterize covalent complex formation, intermolecular ligation, and donor and acceptor requirements for three plasmid-encoded relaxases. We further demonstrate that preassembled TrwC–DNA and MobA–DNA complexes retain ligation activity following delivery to mammalian cells.

We investigated DNA relaxases because their 5′ phosphotyrosine intermediates can transfer the bound DNA strand to a free 3′ hydroxyl terminus. This acceptor chemistry is compatible with the DNA ends generated by commonly used genome editing nucleases, motivating the exploration of relaxases as potential partners for targeted DNA insertion. F TraI-954, R388 TrwC-293, and RSF1010 MobA-254 all efficiently formed covalent complexes and catalyzed intermolecular ligation in vitro. These enzymes accommodated donors of different lengths, with MobA-254 forming covalent complexes carrying donor fragments ranging from 1 to 1,100 nucleotides. The ability of TrwC-293 and MobA-254 to transfer single nucleotides highlights their capacity to join minimal DNA cargo through transesterification of a covalently bound donor. Together with covalent complex formation on kilobase-length donors, these findings suggest potential applications spanning a broad range of DNA cargo sizes.

Using a high-throughput assay, we also defined donor and acceptor sequence preferences and identified sequences that supported more efficient complex formation or intermolecular ligation than the corresponding wild-type partial oriT sequences. The enzymes differed substantially in their acceptor sequence tolerance, with TrwC-293 strongly preferring its wild-type acceptor sequence and MobA-254 tolerating a broader range of sequences. The distinct donor and acceptor sequence preferences, together with differences in activity across substrate configurations, highlight substantial functional diversity among these enzymes. These comparative data provide a reference for selecting relaxases and substrates for DNA-joining applications and identifying constraints that could be addressed through enzyme engineering.

TrwC-293 and MobA-254 catalyzed ligation between ssDNA substrates in HEK293T cells, whereas TraI-954 showed no detectable activity under the conditions tested. These differences highlight the importance of evaluating intracellular activity alongside biochemical performance. MobA-254 also supported ligation to synthetic dsDNA acceptors bearing blunt ends or 5′ overhangs, whereas TrwC-293 did not produce detectable products with these substrates. The combination of broader acceptor sequence tolerance and activity on dsDNA acceptors makes MobA-254 a promising starting point for further development toward targeted DNA insertion. Extending these results to endogenous genomic targets will require a nuclease and relaxase configuration that provides access to a compatible 3′ hydroxyl terminus.

Previous studies have demonstrated the use of relaxases in eukaryotic settings. Two studies show that live bacteria expressing relaxases can facilitate the integration of plasmid DNA into the human genome at low levels^33,34^. Separately, Ali et al. fused the VirD2 relaxase to Cas9 to tether donor templates near a targeted break and improve homology-directed repair in rice^35^. Our work complements these approaches by demonstrating direct intermolecular ligation to DNA acceptors following delivery of relaxase–donor complexes assembled in vitro. Preparing the covalent complex before delivery enables ligation in a single-step strand transfer reaction inside mammalian cells. This approach establishes relaxases as direct DNA-joining tools and provides a foundation for evaluating their future use with site-specific nucleases.

Collectively, the biochemical assays, sequence preferences, and substrate requirements defined here provide a foundation for the development of relaxases as intermolecular DNA ligation tools. The demonstration of intracellular ligation by preassembled complexes extends this characterization to mammalian cells, while the broader substrate tolerance of MobA-254 supports its prioritization for further development. Future efforts to improve intracellular activity and enable access to nuclease-generated DNA termini could advance the development of relaxases as tools for targeted insertion of large DNA cargo into the genome.

## MATERIALS AND METHODS

### Cloning, plasmid construction, and protein purification

Protein-coding DNA sequences for DNA relaxases were synthesized by Twist Biosciences. Fragments were cloned into a modified pET-21 bacterial expression vector via NEBuilder® HiFi DNA Assembly (Cat# E2621S).

Bacterial expression plasmids were transformed into Rosetta™ DE3 competent cells (Millipore Sigma, Cat# 71401). 50 mL of Luria Broth (Fisher Scientific, Cat# BP9723-2) was inoculated with single colonies and grown overnight at 37 °C. The culture was then expanded to 1-2 liters of Terrific Broth (RPI, Cat# T15000) and grown until OD_600_ = 0.6. Cultures were then incubated in an ice bath for 10 minutes prior to induction with 1 mM isopropyl β-D-1-thiogalactopyranoside (IPTG) (Gold Biotechnology, Cat# I2481C100). The cultures were then incubated for 16-20 hours at 18 °C.

Centrifugation at 4000 × g for 10 min collected pellets that were resuspended in 100-150 mL lysis buffer (500 mM NaCl, 50 mM Tris-HCl pH = 7.5, 1 mM TCEP-HCl, and 20 mM imidazole). 1 mM PMSF (TCI, Cat# MFCD00007424), 0.25 mg/mL lysozyme (GoldBio, Cat# L040) and 0.1 mg/mL DNase I (Worthington Bio, Cat# LS002145) were added to the mixture prior to sonication within an ice bath (10-30 minutes total) with rest periods to prevent overheating. Lysate was centrifuged at 40,000 × g for 1 hour before filtering with a 0.22 μm filter. Lysate was injected into a 5 mL HisTrap FF (Cytiva, Catalog #17525501) in a Bio-Rad DuoFlow FPLC. Protein was washed with 150 mL of lysis buffer, and eluted with 40 mL of elution buffer (500 mM NaCl, 50 mM Tris-HCl pH = 7.5, 1 mM TCEP-HCl, and 300 mM imidazole). SDS-PAGE analysis verified fractions containing protein of interest, which were then concentrated using a 10-kDa MWCO concentrator (Sartorius, Cat# 28932360). If necessary, cation exchange chromatography using a 5 mL HiTrap Heparin HP column (Cytiva, Cat# 17040701) was performed to improve protein purity. Protein was washed with Buffer A (50 mM NaCl, 50 mM Tris-HCl pH = 7.5, and 1 mM TCEP-HCl) and eluted over a gradient with Buffer B (2000 mM NaCl, 50 mM Tris-HCl pH = 7.5, and 1 mM TCEP-HCl). Proteins were then concentrated again, and quantified by NanoDrop. Proteins were diluted in relaxase storage buffer (10 mM Tris-HCl, 35 mM (NH_4_)_2_SO_4_, 50 mM KCl, 1 mM DTT, 0.1 mM EDTA, and 50% glycerol) and stored at −80 °C.

For purification of the TrwC-293–donor covalent complex, the reaction was loaded onto a HiTrap Q HP column (Cytiva, Cat# 17115301). Complexes were washed with Buffer A and eluted over a 60 mL gradient with Buffer B. UV absorbance and SDS-PAGE analysis were used to select fractions containing pure TrwC-293–donor covalent complex.

### Relaxase biochemical characterization assays and analysis

All DNA relaxase reactions were performed using Rx buffer (50 mM Tris-HCl pH 7.0, 50 mM NaCl, and 10 mM MgCl_2_). 20 µL complex formation reactions were incubated for 10 minutes at 37 °C for all enzymes except MobA-254 relaxase, which was incubated at 50 °C. Complex formation reactions consisted of 0.5-10 pmol of enzyme and 0.01-100 pmol of donor DNA. Reactions for 4-12% Bis-Tris SDS-PAGE analysis were stopped with 2% LDS dye before running at 200 V for 30 minutes and staining with Coomassie Blue. Capillary electrophoresis was performed with an Agilent Bioanalyzer Protein 230 kit (Cat# NC1938951). 20 µL intermolecular ligation reactions were incubated at 37 °C for 30 minutes and stopped with Gel Loading Buffer II (Invitrogen, Cat# AM8547) and analyzed via 15% TBE–urea PAGE at 170 V for 1 hour. Intermolecular ligation reactions consisted of 0.5-10 pmol of enzyme and 0.1-1 pmol of donor DNA, and 0.1-100 pmol of acceptor DNA. FRET-based reporter assays were performed using an Agilent BioTek Synergy 2 (λex: 483/30 nm and λem: 530/30 nm) at 37 °C for 30-90 minutes.

### High-throughput identification of relaxase sequence preferences

Eight-nucleotide donor and acceptor sequence libraries were ordered from IDT with primer binding sites flanking the variable regions. 20 µL complex formation and ligation reactions were incubated with 2 pmol of relaxase, 0.2 pmol of donor DNA, and 10 pmol of acceptor DNA. Crude reactions were then pulled down with streptavidin beads (NEB, Cat# S1420) and washed four times with TBST (500 mM NaCl). Enriched products were then input into PCR1 (donor/acceptor specific primers) followed by PCR2 (Illumina adapter/barcode primers). Samples were then purified and pooled together for loading onto an Illumina MiSeq (v2 Nano, 2 × 150 bp) with 90,000 reads per sample. Demultiplexed single end reads were used to extract the eight-nucleotide variable region, calculate motif relative abundances, and generate sequence logos from per-position nucleotide frequencies.

### Mammalian cell culture and transfection

HEK293T cells obtained from ATCC (CRL-3216) were cultured and passaged in DMEM (high glucose with GlutaMAX™ supplement and pyruvate) (Gibco, Cat# 10569044), 10% Fetal Bovine Serum (Gibco, Cat# A3160902), and 1X Penicillin-Streptomycin (Gibco, Cat# 15140122) at 37 °C and 5% CO2.

Approximately 5 × 10^5^ HEK293T cells in 48-well plates were transfected with 15 pmol of DNA acceptor using TransIT-X2, according to the manufacturer’s instructions (Mirus Bio, Cat# MIR6000). Six hours later, culture medium was replaced prior to delivery of DNA relaxase covalent complexes using TransIT-X2. Complex formation reactions were performed as described above. 18-20 hours after acceptor delivery, cells were harvested using QuickExtract solution according to the manufacturer’s instructions (Biosearch, Cat# QE0905). Samples were then analyzed via qPCR or via 15% TBE–urea PAGE. Gel images were quantified using ImageJ analysis software.

## ACKNOWLEDGMENTS

We would like to thank all members of the Piyush Jain lab for insightful feedback and suggestions. We are grateful for the support from the Department of Molecular Genetics and Microbiology and the Department of Chemical Engineering at the University of Florida. This work was financially supported in part by the National Institutes of Health (NIH), Grant T32GM136583 (N.R.R.), the NIH-NIGMS Maximizing Investigator’s Research Award (MIRA) R35GM147788 (P.K.J.), Dinesh O. Shah endowed professorship (P.K.J.), and the Exxon Mobil Gator Alumni Faculty endowed professorship (P.K.J.). The content is solely the responsibility of the authors and does not necessarily represent the official views of the National Institutes of Health.

## AUTHOR CONTRIBUTIONS

N.R.R. and P.K.J. conceptualized the ideas. N.R.R. and P.K.J. designed experiments. N.R.R., K.T.B., D.A., S.S., J.G.L., C.M.D.P., D.D., and P.K.J. carried out experiments. N.R.R. and P.K.J. wrote the manuscript, with input and approval from all co-authors.

## COMPETING INTERESTS

N.R.R. and P.K.J. have filed patent applications related to relaxase strand transfer technologies described in this work. P.K.J. is a co-founder of CasNx, Inc. and CRISPR, LLC. The remaining authors declare no competing interests.

