## Supplementary Material for "Repurposing DNA Relaxases for Direct DNA Ligation in Mammalian Cells"

[#]Corresponding author: jainp@ufl.edu

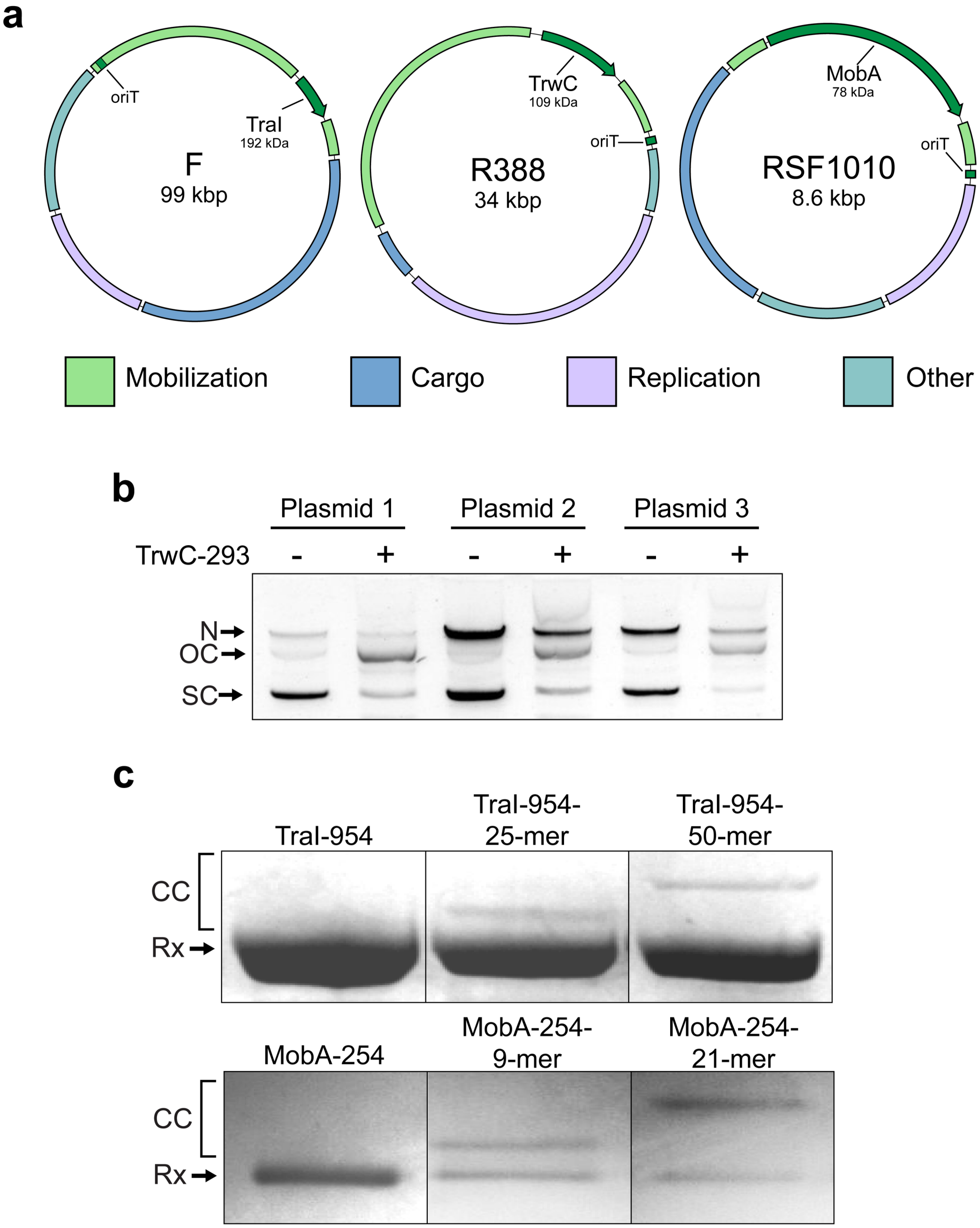



**Figure S1**: **a)** Plasmid maps for F TraI, R388 TrwC, and RSF1010 MobA relaxases. **b)** Confirmation of purified protein activity using a plasmid relaxation assay with TrwC-293 relaxase on three different plasmids. SC = supercoiled, OC = open circle, and N = nicked. **c)** 4-12% Bis-Tris SDS-PAGE analysis of TraI-954 (top) and MobA-254 (bottom) incubated without donor DNA or with ssDNA oligonucleotides. Rx = free relaxase. CC = relaxase-ssDNA covalent complex.

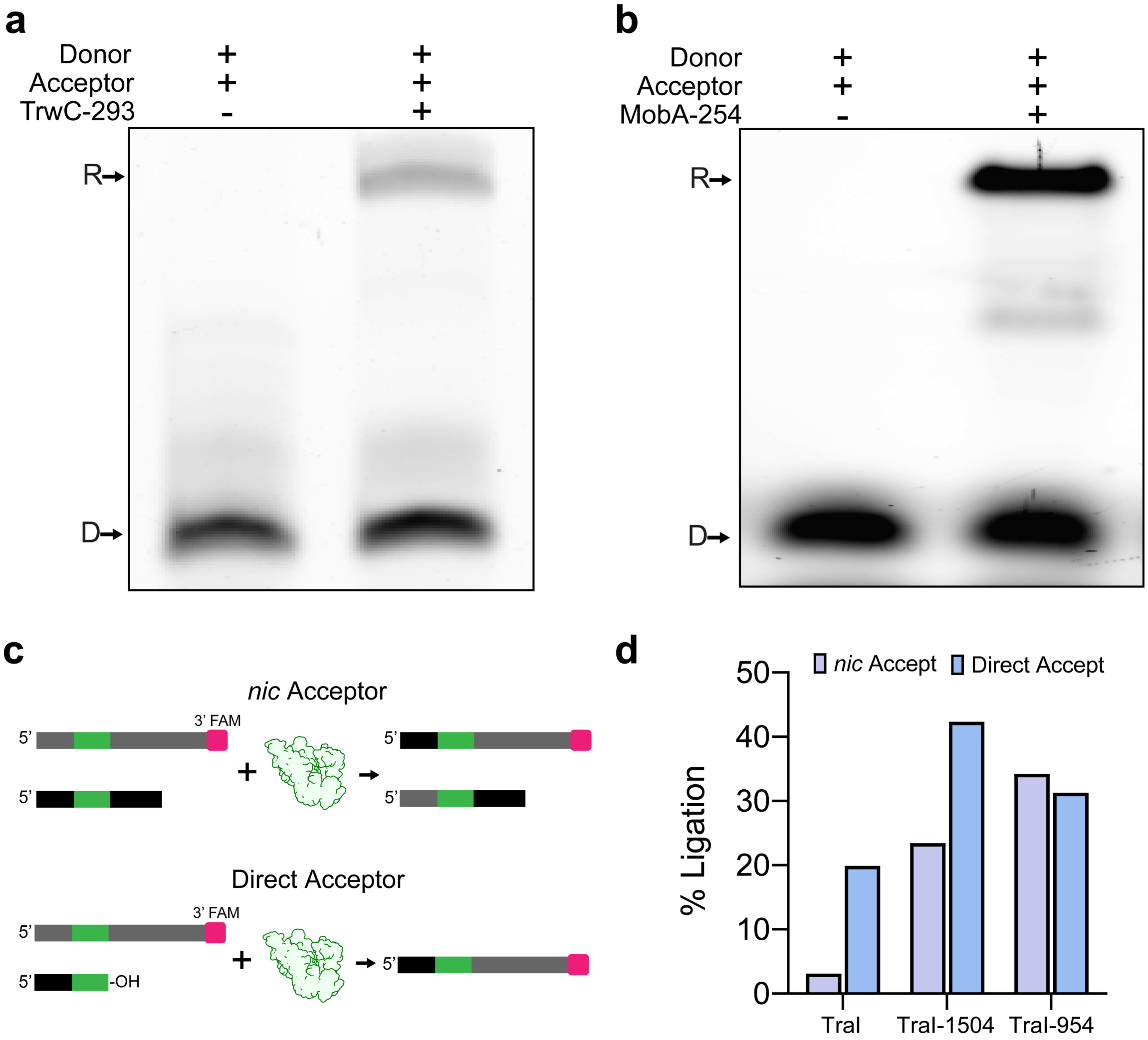


**Figure S2**: 15% TBE–urea PAGE analysis of **a)** TrwC-293 and **b)** MobA-254 intermolecular ligation reactions. D = free FAM-labeled donor DNA. R = recombinant intermolecular ligation product. **c-d)** Intermolecular ligation assays using full-length TraI, TraI-1504, and TraI-954 relaxases. The *nic*-acceptor assay requires cleavage of both ssDNA substrates for strand transfer to occur. The direct-acceptor assay requires donor cleavage followed by transfer to acceptor. Quantification via 15% TBE–urea PAGE**.** Ligation efficiency was calculated as ligated donor divided by total donor, multiplied by 100.

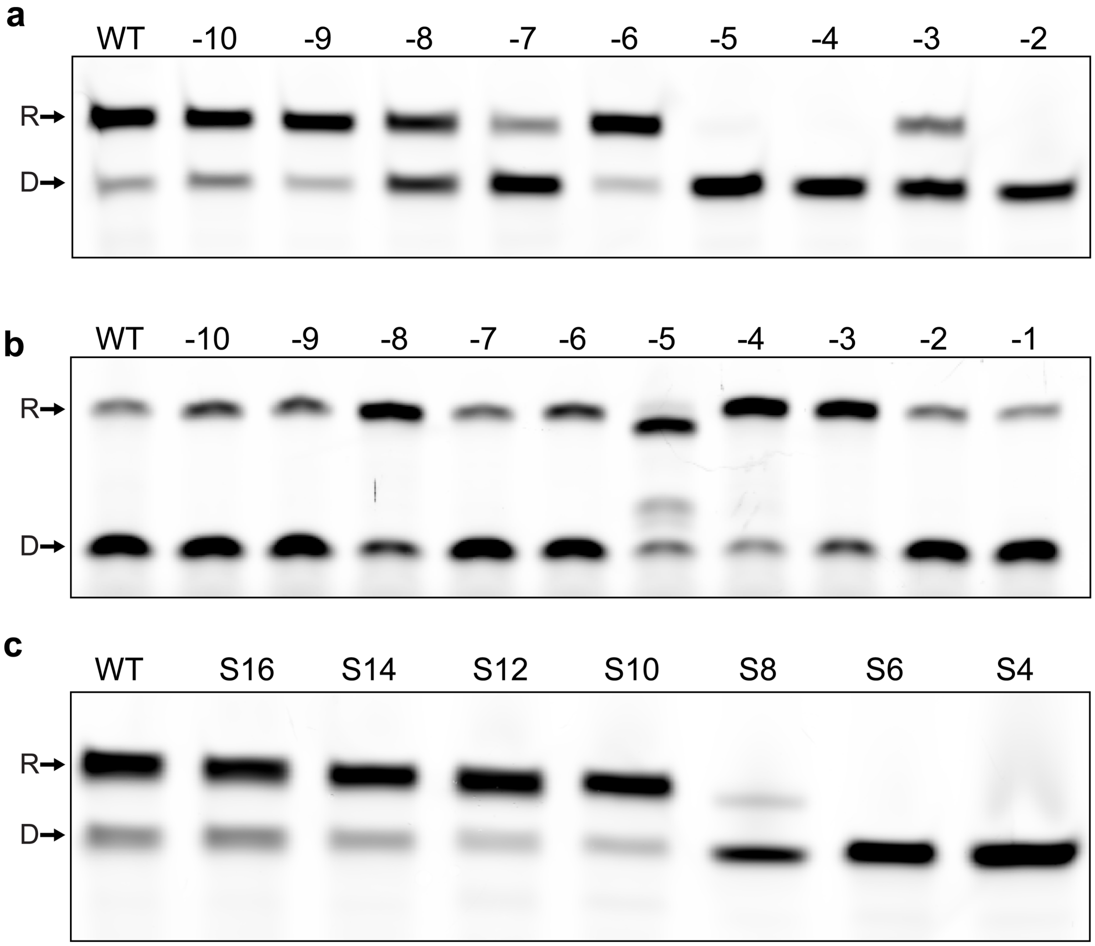


**d**

| | Acceptor | Donor |
|---|---|---|
| *Rank 1* | GGCGGTGT | GCGCGGAG |
| *Rank 2* | GGGGGCGT | GCCGGTCG |
| *Rank 3* | GGTGGTGT | GCCGTCGG |
| *Rank 4* | GGGGGTGC | GCGCGTTG |
| *Rank 5* | GCGGGGGG | GCCGTCGT |
| ⋮ | ⋮ | ⋮ |

**e**

| | Acceptor | Donor |
|---|---|---|
| *Rank 1* | TATTGTCT | GTTGATTT |
| *Rank 2* | CCCAGATT | GTGGATTT |
| *Rank 3* | TCTATAGC | GTCGATTT |
| *Rank 4* | TTGTCTAT | GTAGATTT |
| *Rank 5* | CTGTCTAT | ATTGATTT |
| ⋮ | ⋮ | ⋮ |

**f**

| | Acceptor | Donor |
|---|---|---|
| *Rank 1* | AAGGCGGG | TTCTTCAA |
| *Rank 2* | GAGGTGGA | CAGGCGGC |
| *Rank 3* | AAGGCGAG | TCTTCAAG |
| *Rank 4* | GAGGGGGC | ATCTCGGG |
| *Rank 5* | TGGGGGTC | ATCTCGAT |
| ⋮ | ⋮ | ⋮ |

**Figure S3: a-c**) 15% TBE–urea PAGE images supplementary to Figure 2a-c, respectively. D = free FAM-labeled donor DNA. R = recombinant intermolecular ligation product. The five most abundant acceptor and donor sequences identified by the high-throughput relaxase sequence-preference assay for **d)** F TraI-954, **e)** R388 TrwC-293, and **f)** RSF1010 MobA-254.
